# Subversion of UPR response facilitates hijacking of stress-related host factors and ER membranes by peroxisome- and mitochondria-associated RNA viruses

**DOI:** 10.64898/2026.12.19.775423

**Authors:** Yuyan Liu, Wenwu Lin, Peter D. Nagy

## Abstract

Positive-sense RNA viruses cause diseases by exploiting numerous host resources. Several (+)RNA viruses usurp the ER network to form replication sites that lead to ER stress, triggering unfolded protein response (UPR). However, Tomato bushy stunt virus (TBSV) assembles viral replicase complexes in peroxisomal membranes, whereas the closely-related carnation Italian ringspot virus (CIRV) exploits the outer mitochondrial membrane. It is currently not fully explored how the ER network contributes to TBSV or CIRV replication. In this work, we provide evidence that TBSV and CIRV induce UPR via replication proteins, which sequester BiP luminal ER protein at replication sites leading to induction of both the IRE1/bZIP60 and bZIP28 branches of UPR. However, the activated bZIP28 transcription factor is captured by TBSV p33 in virus-induced replication condensates associated with membranous virus replication organelles (VROs), thus controlling bZIP28 nuclear translocation and facilitating fine-tuning UPR. Knockdown of BiP, bZIP60 and bZIP28 expression resulted in reduced ER membrane enrichment in VROs and inhibition of TBSV replication, suggesting that UPR plays pro-viral functions. Knocking down bZIP28 level reduced the recruitment of cytosolic stress factors, such as ATG2 bulk lipid transfer protein and CDC48 segregase, for viral replication. Inhibition of UPR blocked the enrichment of ER stress factors, such as FAD2 fatty acid desaturase and SEC13 coat protein of COPII vesicles, at viral replication sites. Altogether, regulated induction of UPR by TBSV facilitates hijacking of cytosolic stress factors, ER membranes and ER-resident proteins for pro-viral functions. Thus, non-ER replicating viruses could sophistically exploit UPR and the ER network to provide host factors and lipid and membrane resources for viral replication.

**Authors summary:** Positive-sense RNA viruses of plants and animals cause numerous human diseases and significant losses in agriculture. The plant tombusviruses exploit either peroxisomal membranes or outer membrane of mitochondria for assembly of viral replicase complexes. Nevertheless, these viruses induce ER stress and activate the unfolded protein response (UPR). The UPR is subverted by tombusviruses to support viral replication by co-opting several induced stress host factors. Moreover, UPR is exploited by tombusviruses to alter lipid biosynthesis and transport and expand membrane surfaces for replication. The induced UPR pathway is fine-tuned by the viral replication protein through capturing the activated transcription factor in condensates formed at replication sites. These discoveries advance our understanding of intricate interactions between RNA viruses and host stress responses.

## Introduction

Positive-sense (+)RNA viruses of plants and animals include SARS-CoV-2, flaviviruses and plant potyviruses, which cause numerous diseases in humans and significant losses in agriculture. (+)RNA virus genomes code for a small number of genes that efficiently co-opt host proteins, remodel cellular membranes and rewire cellular pathways to support virus infections and evade host antiviral responses. (+)RNA virus replication depends on the biogenesis of unique viral replication organelles (VROs) containing the viral replicase complexes (VRCs) associated with viral RNAs [1–6]. VROs perform critical functions by concentrating all replication factors into a distinct cytosolic area, enabling spatial and temporal organization of viral replication; and protecting the fragile viral RNAs from degradation by host ribonucleases. VROs are also involved in evasion of the host antiviral defences [7–11].

Among (+)RNA viruses, Tomato bushy stunt virus (TBSV) serves as an outstanding model to dissect virus-host interactions and viral replication based on the surrogate host yeast (*Saccharomyces cerevisiae*) [3, 6, 12]. TBSV has been shown to remodel cellular membranes and alter lipid and other metabolic processes to facilitate infections [13–16]. TBSV has a small (+)RNA genome that codes for five proteins. Among these, two proteins, namely the abundant p33 and p92^pol^ RdRp protein, are essential for replication. Notably, p92^pol^ is translated from the genomic RNA via readthrough of the translational stop codon in p33 ORF. P33 replication protein is the master regulator of VRO biogenesis and it also selectively recruits viral (+)RNA for replication [17, 18].

The TBSV VROs consist of subverted clustered peroxisomes, which donate membranes for VRC assembly, involving membrane invaginations, called spherules [13, 14]. In addition, the membrane-bound TBSV p33 induces phase separation of co-opted cytosolic and nuclear proteins, which surround the peroxisomes and provides pro-viral activities, including *in situ* ATP generation [19–21]. Portion of the ER network is also recruited to the VROs to provide phospholipids and sterols to the growing VROs via hijacked lipid transfer proteins, which operate at virus-induced membrane contact sites (vMCSs) [16, 22]. Surprisingly, the ER could completely support TBSV replication in the absence of peroxisomes in yeast or in vitro reconstituted assays [23, 24], suggesting that ER contains host factors and lipids that are needed for TBSV replication. Accordingly, several ER-associated host proteins were identified that act as pro-viral factors, including SAC1 lipid phosphatase, ER SNARE proteins, VAP27s, etc. [3, 22, 25, 26]. However, it is currently not known how much the ER network contributes to TBSV VRO biogenesis and whether TBSV induces ER stress by exploiting ER-resident proteins and remodelling ER membranes in association with VROs.

Protein synthesis, folding, maturation and intra- and intercellular transport depends on the ER network of interconnected membranes in host cells [27–30]. Overloading of the protein folding capacity of ER leads to ER stress, resulting in the unfolded protein response (UPR) that aims to restore protein homeostasis through reprograming gene transcription. UPR leads to increasing the production of protein chaperones and other house keeping enzymes and induction of ubiquitin-mediated protein degradation (ERAD) or the autophagy machinery [30–32]. Ultimately, failed UPR response to restore protein homeostasis could determine cell fate via inducing programmed cell death/apoptosis [33, 34]. Although UPR was primarily characterized as a response to accumulation of unfolded or misfolded proteins in the ER lumen, evidence indicates that UPR is also tightly coupled to lipid metabolism and the physical properties of ER membranes [35]. ER is the major site of phospholipid, sterol and neutral lipid synthesis, and alterations in ER lipid composition, lipid saturation, abundance, PC/PE ratio or perturbation of membrane thickness, fluidity, curvature and lipid packing could trigger ER membrane stress and UPR [36, 37]. UPR then induces expression of enzymes involved in lipid metabolism that leads to adjustment of membrane lipid composition and promotion of ER membrane expansion [34].

The UPR responses depend on two parallel pathways in plants [38], whereas mammals have three UPR pathways [32]. The most conserved one is based on the inositol-requiring enzyme (IRE1), which manifests its activity through inducing the production of bZIP60 transcription factor via unconventional splicing of bZIP60 mRNA in the cytosol (similar to XBP1 in mammals) [39, 40]. The second UPR pathway depends on the ER resident basic leucine zipper 28 (bZIP28) stress sensor (similar to the mammalian ATF6), which translocates to Golgi upon ER stress, followed by endopeptidase cleavages that lead to the release of the N-terminal segment of bZIP28 from the Golgi membrane. Then, the activated bZIP28 relocalizes to the nucleus to act as a transcription activator [38]. The two branches of UPR act in coordination and in partially redundant roles in plants. Importantly, the luminal domains of both IRE1 and bZIP28 stress sensors interact with BiP (binding immunoglobulin protein), an ER resident HSP70 chaperone, in their inactive forms [38]. However, accumulation of misfolded ER luminal proteins or ER membrane proteins induces the dissociation of BiPs from the above core ER stress sensors, which subsequently launches the activation of ER stress signaling, the UPR response [41].

Many (+)RNA viruses of animals and plants replicate on the ER membrane and express ER-localized viral proteins, which intensively remodel ER membranes to promote VRC formation. Robust virus protein synthesis can exceed the folding capacity of ER network [27, 28, 42]. Therefore, these viruses frequently induce ER stress and UPR, which must be regulated by viruses to prolong cell survival and prevent rapid cell death, thus leading to successful infections [27, 28]. (+)RNA viruses replicating in ER membranes frequently reprogram UPR responses for beneficial effects on virus replication, while viral proteins could also prevent the UPR-induced cell death pathways by, for example, interacting with or degrading GRP78 (BiP) [43, 44]. Hepatitis C virus NS5A and NS4B localize to lipid droplets (LD) and modify LD-ER interface causing lipotoxic stress and UPR [45]. IRE1/bZIP60 pathway is induced by several viruses, including potyviruses and potexvirus infections in plants by expressing viral UPR elicitor proteins [46, 47]. Altogether, UPR can act either as an antiviral host defense pathway by leading to the degradation of select viral proteins or pro-viral by providing host components hijacked for viral replication or assembly [28]. However, many questions in (+)RNA virus and UPR interactions remain unresolved.

Interestingly, TBSV exploits the peroxisomal membranes, whereas the closely-related carnation Italian ringspot virus (CIRV) subverts the outer membrane of mitochondria for assembly of VRCs [48, 49], which might help these viruses escape from activation of the antiviral defensive branch of UPR. However, in this paper, we show that tombusviruses do induce both branches of UPR by binding of the viral p33 replication protein to BiP. The UPR response is subverted by tombusviruses to support viral replication by hijacking several induced stress factors, including ATG2 lipid transport protein, FAD2 lipid modification enzyme, and recruiting CDC48 ERAD protein for replication. However, the induced UPR pathway is controlled by the p33 replication protein through capturing the activated bZIP28 transcription factor in vir-condensates associated with VROs. Overall, the UPR pathway is exploited by tombusviruses to alter lipid biosynthesis and transport and expand membrane surfaces for replication. These discoveries further advance our understanding of intricate interaction between (+)RNA viruses and host stress responses.

## Results

### Robust ER membrane enrichment within tombusvirus VROs in plants

To learn more about the role of the ER network in tombusvirus VRO biogenesis, we first measured the extent of ER membrane enrichment within the tombusvirus VROs. We co-expressed the ER membrane marker, RFP-CTT [50], with the TBSV BFP-tagged p33 replication protein in *N. benthamiana* leaves. Confocal microscopy-based 3D imaging of the whole p33-decorated VROs versus whole cells revealed ∼5-fold enrichment of ER membrane in VROs versus in the cytosol (Fig 1A-C). The ER membrane signal partially overlapped with p33-BFP in VROs (Fig 1B) as observed previously [19, 22]. Moreover, both the peripheral and perinuclear ER signals were dimmed outside of VROs when compared with those in cells not expressing p33-BFP (S1 Fig). Portions of the subverted ER membranes formed numerous membrane contact sites, called virus-induced vMCS, with the VRO membranes, as demonstrated by the interaction between the ER resident VAP27-3 (also called PVA12) and TBSV p33 detected via BiFC (Fig 1D), suggesting active interactions between the co-opted ER and VROs. The critical role of vMCS in sterol transport from the ER to tombusvirus VRO membranes has been demonstrated before [22]. The vMCS is induced by the TBSV p33 protein and contains several co-opted host proteins, such as tethering proteins VAPs, ATG11 and FIS1 and oxysterol-binding ORP3 proteins [22, 51, 52]. Altogether, these observations confirmed the robust recruitment and enrichment of subverted ER membranes in the peroxisome-based TBSV VROs.

**Fig 1.**
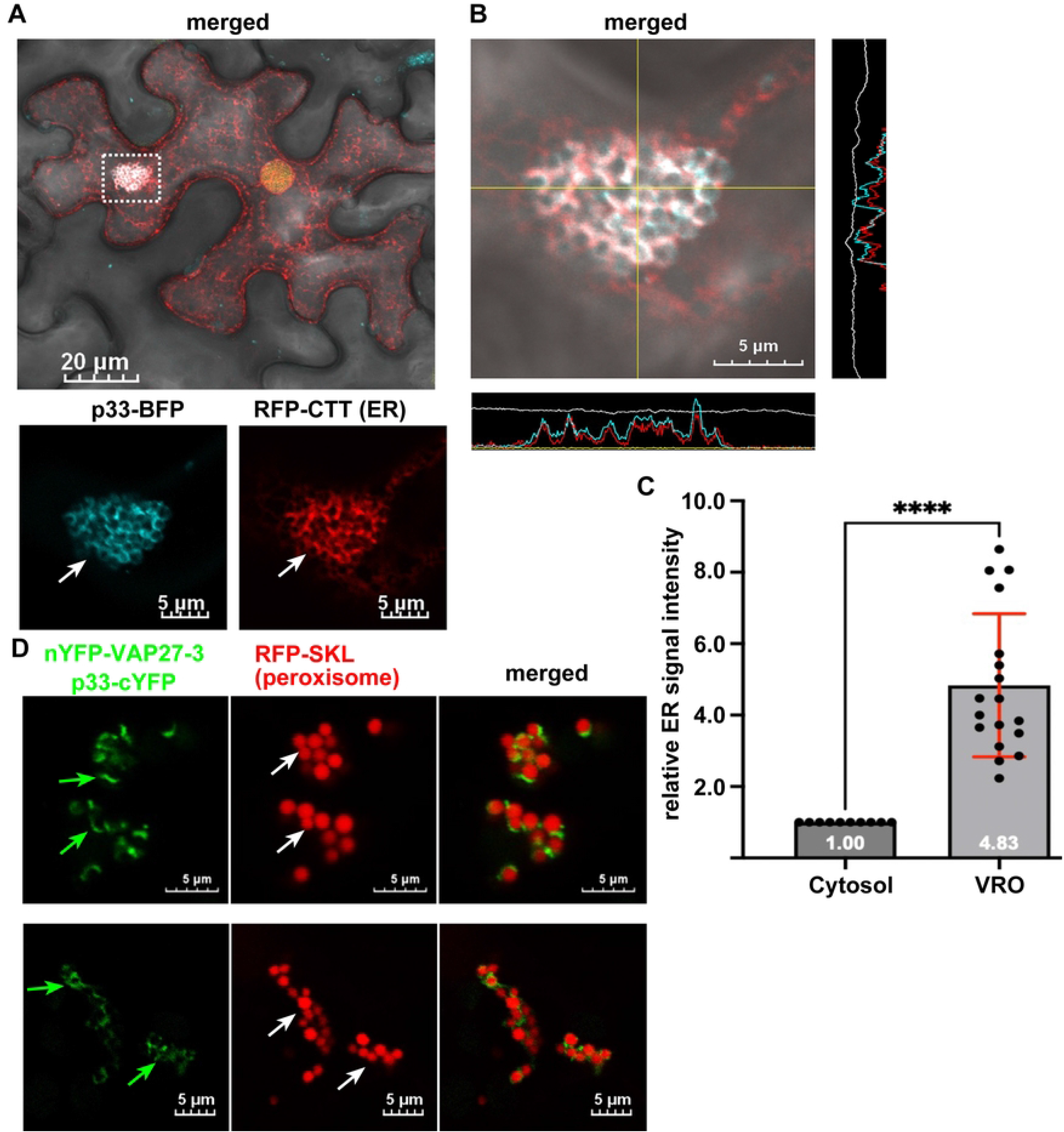
Enrichment of ER membranes in TBSV VROs. (A) Top: Confocal microscopy image (Z-stack) shows co-localization of TBSV p33-BFP and RFP-CTT ER membrane marker in VRO in *N. benthamiana* leaves. Bottom panels show confocal images of a single VRO (blue) and the enriched ER membrane (red) marked by an arrow. The boxed area in the top panel is magnified in panel (B). Line-scan analysis indicates the co-localization of p33-BFP and the ER marker. (C) Graph shows the quantification of RFP-CTT (ER) signals in VROs versus in the whole cells (outside of the VRO area). The Student’s t-test was used to determine statistical significance, with p < 0.0001 denoted by ****. (D) BiFC assay shows interactions between TBSV p33 replication protein and the ER resident VAP27-3 membrane contact site (MCS) protein in *N. benthamiana* cells. The merged images show co-localization of the BiFC signals with RFP-SKL peroxisomal marker, indicating that the interactions between p33 and VAP27-3 proteins occur within VROs visible as peroxisome clusters. Scale bars represent 5 μm. Each experiment was repeated three times.

### Tombusvirus replication proteins induce ER stress responses in plants

The robust recruitment of ER membranes into TBSV VROs and extensive vMCS formation made us wonder if TBSV infection might cause ER stress during plant infections. First, we measured the accumulation of BiP HSP70-like ER residential chaperone in leaves infected with TBSV. After 2-day infection with TBSV, inoculated leaves accumulated 50% increased level of BiP protein (Fig 2A, lanes 1-4 versus 5-8) and ∼two-fold increased BiP mRNA transcripts (Fig 2A). The closely related mitochondria-associated CIRV also induced BiP protein level by 76% and BiP mRNA expression by ∼10-fold (Fig 2A). The spliced bZIP60 (bZIP60s), the IRE1 response branch of UPR, was enhanced by ∼8-fold, whereas bZIP28 and bZIP17 mRNA expression was increased by ∼3-fold by TBSV infection (Fig 2B). The mitochondria-based CIRV infection induced even more robust increase of bZIP60s and bZIP28 expression (Fig 2C). Both the unspliced form (bZIP60u) (S2 Fig) and the spliced form bZIP60s (Fig 2C) showed ∼10-fold increased transcription after 50-60 h CIRV infection in *N. benthamiana* leaves. These data confirmed that tombusvirus infections induce both the IRE1 and the bZIP28 branches of UPR.

**Fig 2.**
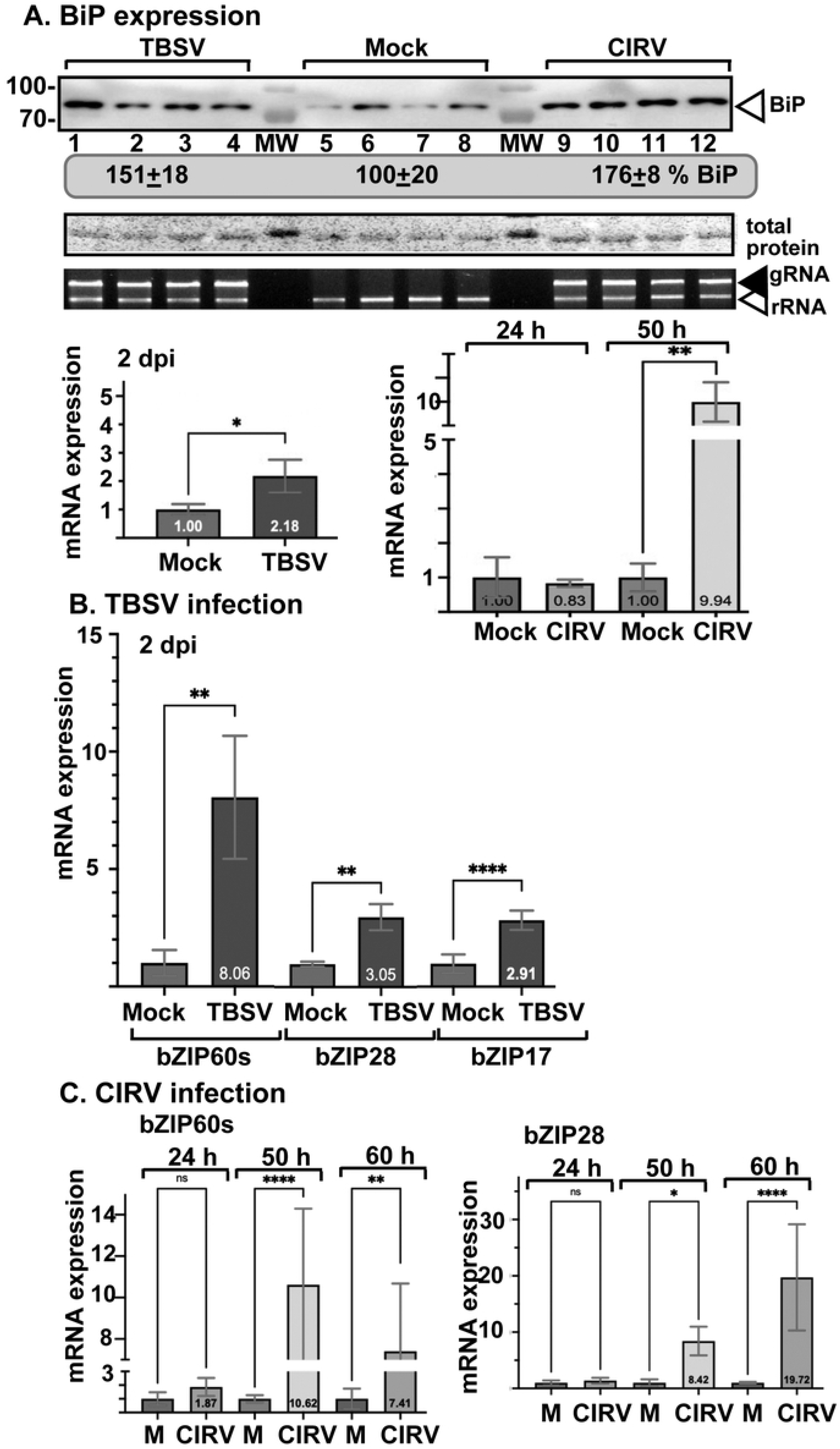
Induction of BiP and ER stress sensors during tombusvirus infections. (A) Western blot analysis shows BiP protein levels in either TBSV or CIRV inoculated leaves at 2 dpi versus mock treated leaves. BiP was detected by anti-BiP antibody. Expression of BiP mRNA level was determined by real-time quantitative RT-PCR in inoculated leaves by TBSV or CIRV. (B-C) Expression of spliced bZIP60 (bZIP60s), bZIP28 and bZIP17 mRNA was determined by real-time quantitative RT-PCR in inoculated leaves by TBSV or CIRV. See further details for Student’s t-test in Fig 1. Each experiment was repeated three times.

To test if the TBSV replication proteins are responsible to induce UPR in plants, we transiently co-expressed p33 and p92^pol^ replication proteins with or without the replicon RNA, which supports robust RNA amplification when co-expressed in plants (S3A Fig) [53]. Interestingly, both the IRE1 and the bZIP28 UPR pathways were induced by the co-expression of p33 and p92^pol^ after 24 h even in the absence of RNA amplification (S3B Fig). While bZIP28 expression declined at 48 h, bZIP60u and bZIP60s expression remained high in samples supporting repRNA accumulation (S3B Fig). These data suggest that ER stress responses are induced by p33 and p92^pol^ in plant cells and viral RNA replication might help extending the UPR response longer.

### UPR facilitates Tombusvirus replication by subversion of ER membrane expansion in plants

To test if the induced UPR might affect TBSV infection, first we took advantage of yeast-based TBSV replication assay [54] due to the presence of a single *BiP* gene, called *KAR2* in *S. cerevisiae*. The essential *KAR2* gene expression was placed under the galactose-inducible *GAL1* promoter in haploid BY4741 strain (Fig 3A). Because Kar2p (BiP) has a very long half-life, we placed GAL1::KAR2 yeast in glucose media for 24 h to suppress Kar2p expression. Then, we transferred yeast to 2% galactose containing media for 2, 4 or 6 hours to induce Kar2p, followed by transferring back to glucose media up to a combined total of 24 h. TBSV repRNA replication was induced from plasmids at the 0 time-point until 24 h time-point. Similarly grown wt BY4741 yeast was used as a control. Western blot analysis showed the increased accumulation of Kar2p up to 174% after 6 h of growth in galactose media (Fig 3A, lane 4). Interestingly, TBSV repRNA replication also increased up to 253% after 6 h of growth in galactose plus 18 h in glucose media (Fig 3A). Similar growth conditions in wt BY4741 yeast did not change Kar2p expression and TBSV repRNA replication (Fig 3A, lanes 5-8). The positive correlation between Kar2p accumulation and TBSV repRNA accumulation in yeast suggests that Kar2p plays a pro-viral function. However, very high expression level of Kar2p in GAL1::KAR2 yeast (S4 Fig) inhibited TBSV repRNA replication, suggesting that the amount of Kar2p/BiP is critical during TBSV replication.

**Fig 3.**
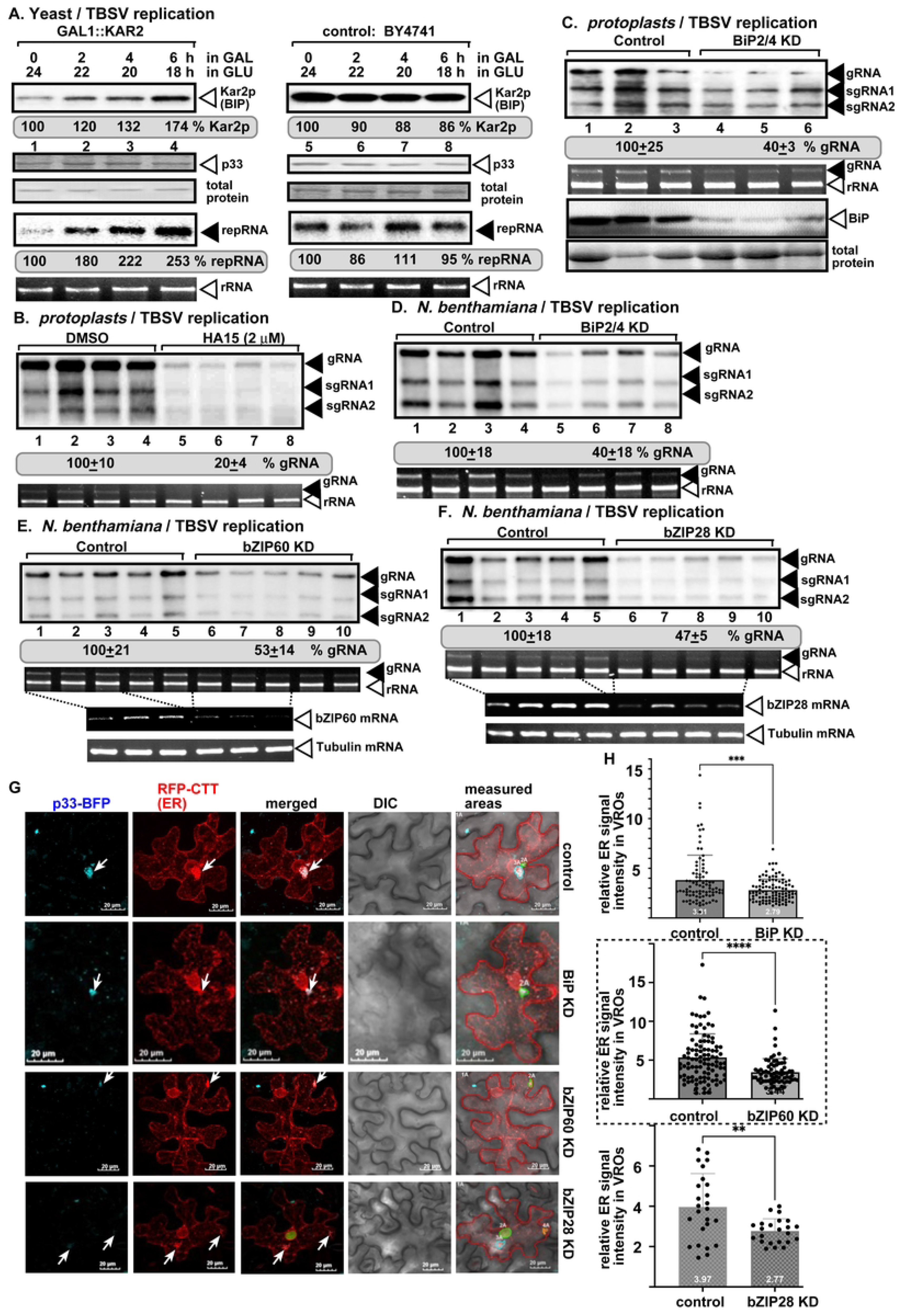
Inhibition of BiP/Kar2p reduces TBSV replication and ER enrichment in VROs. (A) Top panels: Western blot shows the accumulation of Kar2p (BiP homolog) and p33 replication protein in yeast expressing Kar2p from GAL1 promoter (lanes 1-4) or its natural promoter (lanes 5-8). Kar2p was detected with anti-Kar2p antibody, whereas Fag-p33 was detected by anti-Flag antibody. Bottom panels: Northern blot shows accumulation of TBSV replicon (rep)RNA in yeast. (+)repRNA was detected with a DIG-labeled complementary RNA probe. Note that yeasts expressed p33 and p92^pol^ replication proteins and the repRNA from plasmids that support repRNA replication. (B) Treatment of *N. benthamiana* protoplasts with BiP inhibitor HA15 inhibits TBSV replication. Northern blot analysis shows the accumulation of TBSV (+)RNAs in HA15 or DMSO-treated cells. (C) *N. benthamiana* protoplasts with knocked down BiP2/4 levels support reduced TBSV replication. Note that *N. benthamiana* plants were agroinfiltrated with VIGS constructs 12 days prior to protoplasts isolation. Northern blot was used to detect TBSV (+)RNAs, whereas western blot was used to detect reduced BiP levels with anti-BiP antibody. (D) *N. benthamiana* plants with knocked down BiP2/4 levels support reduced TBSV replication. Northern blot was used to detect TBSV (+)RNAs in total RNA samples. (E-F) *N. benthamiana* plants with knocked down bZIP60 or bZIP28 levels support reduced TBSV replication. Note that *N. benthamiana* plants were agroinfiltrated with VIGS constructs 12 days prior to TBSV inoculation. Northern blot was used to detect TBSV (+)RNAs in total RNA samples. (G) Confocal microscopy images (Z-stack) show co-localization of TBSV p33-BFP and RFP-CTT ER membrane marker in VROs in *N. benthamiana* leaves with knockdown of BiP, bZIP60 or bZIP28 versus control. Single VRO (blue) and the enriched ER membrane (red) are marked by arrows. (H) Graph shows the quantification of RFP-CTT (ER) signals in VROs versus in the whole cell (outside of the VRO area). See further details in Fig 1C. Each experiment was repeated three times.

To test if the homologous BiPs play pro-viral roles, we applied HA15 chemical inhibitor, which selectively blocks the ATPase activity of BiPs [55]. Treatment of *N. benthamiana* protoplasts (single plant cells lacking cell walls) with HA15 (2 μM), which had no inhibitory effect on protoplasts survival or induction of BiP expression by TBSV (S5 Fig), inhibited TBSV accumulation (Fig 3B) by ∼5-fold, confirming that ATPase function of BiP is needed for proviral function in plant cells. HA15 treatment also inhibited replication of the mitochondria-associated CIRV in protoplasts (S5A Fig).

To further test the role of BiP in tombusvirus replication, we knocked down BiP2 and BiP4, two highly homologous genes [56], in *N. benthamiana*, followed by protoplasts isolation and transfection with TBSV. Northern blot analysis of total RNA samples obtained from protoplasts 48 h after transfection revealed ∼2.5-fold reduction in TBSV RNA accumulation in BiP2/4 KD cells when compared to nonsilenced control cells (Fig 3C, lanes 4-6 versus 1-3). Knockdown of BiP2/4 expression in *N. benthamiana* plants inhibited TBSV (Fig 3D), CIRV and the closely related cucumber necrosis virus (CNV) replication (S6A-B Fig) by ∼2-fold, further supporting the pro-viral role of BiP in tombusvirus replication. Knockdown of BiP2/4 expression in *N. benthamiana* plants had no phenotypic effect (S6A Fig).

To further test the effect of UPR on tombusviruses, we also knocked down bZIP60 (effector of the IRE1 branch of UPR) and bZIP28 expression in *N. benthamiana*. The accumulation of either TBSV (Fig 3E-F) or CNV (S6C-D Fig) RNAs were inhibited in both bZIP60 and bZIP28 KD plants by ∼2-fold, suggesting that both UPR branches are involved in tombusvirus replication. Dual silencing of bZIP60 and bZIP28 enhanced the inhibitory effect to ∼3-fold (S6E Fig), albeit the dual knockdown was only partially effective in co-silencing of these genes. Overall, the obtained data suggest that both UPR branches are involved in tombusvirus replication, playing overlapping pro-viral roles.

To test if UPR is involved in the enrichment of ER membranes in tombusvirus VROs, we used confocal microscopy-based 3D imaging of the ER network in the whole VROs versus whole cells. Knockdown of BiP, bZIP60 and bZIP28 expression resulted in significant decrease (between 15-35%) in ER membrane enrichment in VROs versus in the remaining portion of the whole cells (Fig 3G-H). The decreased enrichment of ER membranes in VROs when UPR was inhibited due to down-regulation of either bZIP60 or bZIP28 expression suggests that the UPR-driven ER membrane expansion is subverted by TBSV for VRO biogenesis.

### TBSV p33 binds to BiP resulting in sequestration in VROs in plants

Confocal microscopy showed co-localization and enrichment of RFP-tagged BiP4 with p33-BFP in VRO-like structures containing clustered peroxisomes in *N. benthamiana* cells, on the contrary with the widespread distribution of BiP4 in the ER network in the absence of p33 (Fig 4A-B).

**Fig 4.**
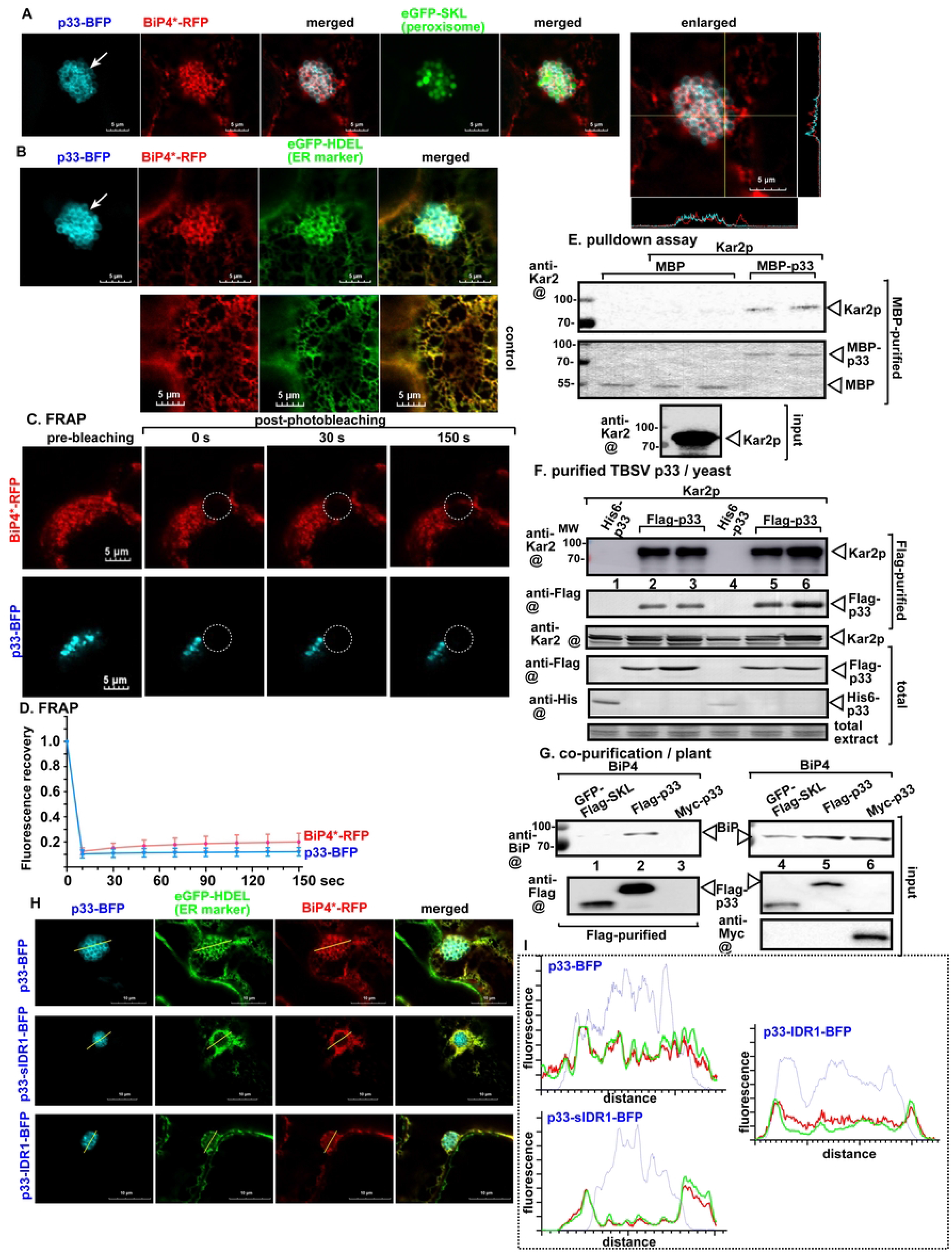
Recruitment of BiP/Kar2p by TBSV-p33 into VROs in *N. benthamiana*. (A-B) Confocal microscopy images show co-localization of TBSV p33-BFP and BiP-RFP-HDEL (BiP4*-RFP) in VROs in *N. benthamiana* leaves. Note that we incorporated HDEL at the C-terminus behind RFP to preserve the C-terminal (original) location of ER retention signal. ER was visualized with eGFP-HDEL luminal marker (panel B), whereas peroxisomes were visualized via eGFP-SKL (panel A). VRO is marked by an arrow. Scale bars represent 5 μm. (C) FRAP analysis demonstrates limited fluorescence recovery of BiP4*-RFP signals after photobleaching within a single VRO induced by TBSV p33-BFP in a *N. benthamiana* cell. The white line marks the boundary of the photobleached region. Scale bars represent 5 μm. (D) The graph shows the extent of fluorescence recovery of BiP4*-RFP within VROs at a given time point. 6-to-8 VROs from three independent plants were tested. Error bars show SE. (E) Pull-down assay indicates direct interactions between TBSV p33 and Kar2p. The bound or input proteins were detected via western blot with anti-Kar2p antibody. The purified MBP-p33 and MBP were visualized in Comassie Blue-stained gels. (F) Co-purification of yeast Kar2p with TBSV Flag-p33 from yeast subcellular membranes. Top two panels: Western blot of co-purified Kar2p (lanes 2-3 and 5-6) with Flag-affinity purified Flag-p33. We used anti-Kar2p antibody and anti-Flag antibody. The negative control was from yeast expressing His_6_-p33 purified in a Flag-affinity column (lanes 1 and 4). Bottom three panels: Western blot of total Kar2p, Flag-p33 and His_6_-p33 in total yeast extracts. (G) Co-purification of NbBiP4 with TBSV Flag-p33 replication protein from *N. benthamiana* subcellular membranes. *N. benthamiana* transiently expressed the untagged BiP4 and Flag-p33, or negative controls Myc-p33 or GFP-Flag-SKL. Left two panels: Western blot of co-purified BiP4 (lanes 2) with Flag-affinity purified Flag-p33 from solubilized membrane fraction of *N. benthamiana*. We used anti-BiP antibody, wich detects all BiPs and anti-Flag antibody. Right three panels: Western blot of total BiPs, Flag-p33, GFP-Flag-SKL and Myc-p33 in total plant extracts. (H) Confocal microscopy images show co-localization of BiP4*-RFP and eGFP ER marker with wt p33-BFP (top panel) or the two mutant p33-BFPs (bottom panel). See S8C Fig for the schematic representation of the p33 mutants. (I) Analysis of enrichment and colocalization of BiP4*-RFP (red line) and ER (green line) in VROs (blue line) via a line scan plot using image J software. Each experiment was repeated three times.

Interestingly, the related CIRV p36 replication protein recruited BiP4 to the mitochondria-associated VROs in *N. benthamiana* cells (S7 Fig). FRAP analysis revealed that the RFP-BiP4 fluorescent signal did not recover in the VRO region (Fig 4C-D), suggesting that BiP4 was located in the subverted ER, likely bound to p33, whose signal did not recover due to its membrane-bound form [19]. The FRAP data excluded that BiP4 is recruited into cytosolic vir-condensates associated with VROs.

To test if TBSV p33 could bind to BiP, we took advantage of yeast Kar2p (BiP homolog). Multiple plant BiPs could complement Kar2p function during ER stress in yeast [57], making yeast suitable to study BiP functions. First, we performed protein pulldown experiments with purified MBP-p33 and yeast total protein extract [58, 59]. The p33-bound Kar2p was detected using western blotting with anti-Kar2p antibody (Fig 4E), showing that p33 can bind to Kar2p *in vitro*. To test if the membrane-bound p33 binds to Kar2p, we purified Flag-p33 from the membrane-enriched fraction of yeast on a Flag column [58]. Western blot analysis using anti-Kar2p antibody (Fig 4F) demonstrated the efficient co-purification of Kar2p, suggesting that TBSV p33 interacts with Kar2p in membranous environment. Co-immunoprecipitation experiments from membrane fraction of *N. benthamiana* also showed that BiP4 interacts with the TBSV Flag-p33 replication protein (Fig 4G, lane 2).

The TBSV p33 has two transmembrane domains and cytosolic N-terminal domain involved in peroxisomal and ER membrane localization [48, 49, 60] and a cytosolic C-terminal domain involved in viral (+)RNA binding, p92 RdRp binding and vir-condensate formation [18, 19, 61, 62]. Between the two transmembrane regions, there is a short loop sequence that is predicted to form two short β-strands (β1 and β2 in S8A Fig). This loop region is predicted to have luminal exposure, which might interact with BiP present in the ER lumen. We tested the binding of short β-strand deletion p33 mutants to Kar2p, which revealed reduced co-purification of Kar2p from yeast membrane fraction (S8B Fig, lanes 2-3 versus 1). These data support that the luminal-exposed loop region of p33 could be involved in binding and recruiting Kar2p/BiP in the ER membranes.

The residual binding of Kar2p to p33 mutants (S8B Fig), however, indicates that additional factors might also be involved in recruitment of BiP to VROs. We predicted that the gel-like vir-condensate induced by p33 and localized between the hijacked peroxisomes and ER membranes [19] could induce ER membrane deformation through wetting, which may cause irregularity in lipid packing at the luminal leaflet or inducing lipid demixing of the co-opted ER domain (see Discussion). Based on this model, we tested BiP recruitment to VROs with p33 mutants that formed more dynamic (more liquid-like) vir-condensates (S8C Fig) [19]. Interestingly, transient expression of p33 mutants (i.e., p33-IDR1 and p33-sIDR1) led to limited recruitment of BiP4 and the ER membrane mostly to the outer periphery of VROs (Fig 4H-I and S8D-E). This is very different localization pattern from the efficient recruitment of BiP4 and the ER membrane within the entire VROs in the presence of wt p33 (Fig 4H-I and S8D). Transient expression of p33-sIDR1 showed reduced level (by ∼40%) of bZIP60s in comparison with the WT p33, suggesting that the physical property of the vir-condensate affects induction of bZIP60 branch of UPR (S8F Fig).

The enhanced “hardening” (solidification) of the vir-condensate by targeting the killswitch micropeptide to the ALFA-tagged p33 [63] (S8G Fig) did not further enhance the recruitment of BiP4 to VROs in comparison with p33-ALFA induced VROs (S8H-I Fig). This might be due to maximum level of BiP4 recruitment into VROs under both conditions. Based on these experiments, we propose that p33 recruits BiP to VROs both via direct binding and indirectly, via induction of gel-like vir-condensates that possibly disrupts ER membrane structure through wetting in VROs.

Altogether, the binding of p33 to the ER-resident BiP and the recruitment of BiP to VRO in the subverted ER membrane is predicted to inhibit BiP interaction with the ER stress sensors (i.e., IRE1 and bZIP28), that leads to activation of UPR stress response observed during tombusvirus infections (Fig 2).

### Tombusviruses regulate bZIP28 activity through trapping in VROs in plants

To test if additional UPR factors are enriched in VROs, we transiently co-expressed TBSV p33-BFP with RFP-tagged UPR sensors in *N. benthamiana* leaves. Confocal microscopic analysis revealed the enrichment of the ER stress sensors IRE1a, IRE1b, bZIP28a and bZIP28b in the peroxisome-associated TBSV p33-induced VROs (S9 Fig). The enrichment of the ER-resident UPR sensors in VROs might be the consequence of ER membrane enrichment in VROs as shown in Fig 1A. Nevertheless, the enrichment of these UPR sensors in VROs might facilitate tombusviruses to regulate UPR response during infections.

To test if TBSV might directly regulate UPR, we followed the distribution of C-terminally-truncated bZIP28 UPR transcription factor, which mimicks the processed and activated bZIP28 in *N. benthamiana* cells (Fig 5A). Upon ER stress, bZIP28 is translocated from ER to Golgi, where it is cleaved by host protease(s) that release the N-terminal active segment of bZIP28 transcription factor [38]. Then, the activated bZIP28 is translocated to nucleus to promote the expression of selected group of genes. Indeed, we find that the C-terminally truncated bZIP28ΔC (Fig 5A) is efficiently translocated to the nucleus (Fig 5B, bottom panel). Interestingly, distribution of active form-mimicking RFP-tagged bZIP28ΔC is dramatically altered by p33 expression or TBSV infection in *N. benthamiana* cells (Fig 5B, top panels). The robust relocalization of RFP-bZIP28ΔC to the VROs (Fig 5B, top panels) in the presence of TBSV p33 or CIRV p36 replication proteins (S10A Fig) suggests that tombusviruses “capture” bZIP28ΔC in VROs to limit its transcription factor activity in the nucleus, thus dampening the UPR response during tombusvirus infection. Accordingly, BiFC approach demonstrated that bZIP28ΔC interacts with TBSV p33 (Fig 5C) or CIRV p36 (S10B Fig) in VROs in plant cells, which demonstrates that p33 and p36 can capture and enrich bZIP28ΔC transcription factor in VROs.

**Fig 5.**
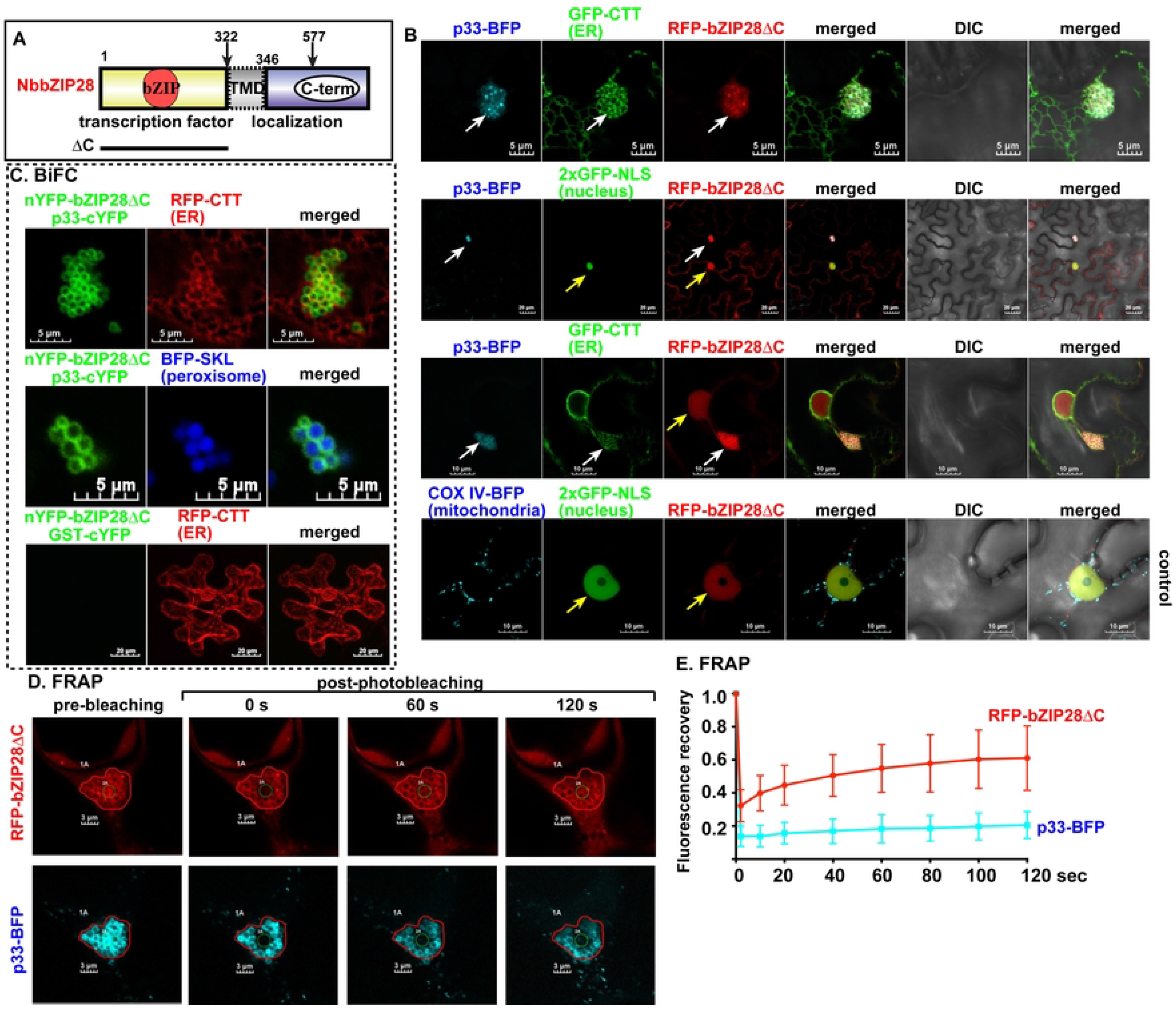
Sequestration of the activated bZIP28 transcription factor in TBSV VROs. (A) Schematic illustration of protein domains of the full-length *N. benthamiana* bZIP28 ER stress sensor. ER stress-induced translocation of bZIP28 from ER to Golgi is followed by dual cleavages by proteases that release (the C-terminal truncated) N-terminal segment (yellow box) of bZIP28 from Golgi membrane. Then, the activated bZIP28 transcription factor translocates to the nucleus. The shown C-terminal truncation mimicks the proteases processed activated bZIP28. (B) Confocal microscopy images show co-localization of TBSV p33-BFP and RFP-bZIP28ΔC in VROs in *N. benthamiana* leaves. VROs are marked by white arrows, whereas the nucleus is pointed at by yellow arrows. Bottom panel shows the nuclear localization of RFP-bZIP28ΔC in the absence of viral components. (C) Interactions between TBSV p33-cYFP and nYFP-bZIP28ΔC protein was detected by BiFC. Top two panels: The merged images show efficient co-localization of enriched ER membranes and clustered peroxisomes with the BiFC signal, indicating that the interactions between p33 and bZIP28ΔC occur in VRO compartments. (D) FRAP analysis demonstrates fluorescence recovery of RFP-bZIP28ΔC signals after photobleaching within a single VRO induced by TBSV p33-BFP in a *N. benthamiana* cell. Scale bars represent 3 μm. See further details in Fig 4C. (E) The graph shows the extent of fluorescence recovery of RFP-bZIP28ΔC signals within VROs at a given time point. 6-to-8 VROs from three independent plants were tested.

Because TBSV VROs consist of membranous portion and the associated vir-condensate portion, we performed FRAP experiments that demonstrated the recovery of the fluorescent signal of RFP-bZIP28ΔC, suggesting that the subverted bZIP28ΔC is part of the vir-condensate. On contrary, p33-BFP fluorescent signal did not recover, confirming that p33 is part of the membranous portion of the VROs (Fig 5D and E), as shown before [19]. Similar experiments with the mitochondria-associated CIRV p36 replication protein also showed that bZIP28ΔC is redistributed to CIRV vir-condensates (S10C-D Fig). The p33 mutant (i.e., p33-sIDR1, S8C Fig) that forms more dynamic (more liquid-like) vir-condensates enriched bZIP28ΔC in VROs despite the more dynamic behavior of bZIP28ΔC (fast and almost complete RFP signal recovery after photobleaching in VRO, S10E-G Fig). These data further suggest that vir-condensate could serve as a trap to keep bZIP28ΔC in the cytosol and dampen UPR.

Over-expression of bZIP28ΔC resulted in significant (between 35-48%) decrease in ER membrane enrichment in TBSV VROs and led to reduction in TBSV replication (S11A-C Fig), suggesting that high level UPR is inhibitory for VRO biogenesis and TBSV replication, as it was also seen with Kar2p (S4 Fig) and BiP4 over-expression (S11D Fig).

### Hijacking of stress-related host factors is facilitated by subversion of UPR during tombusviruses replication

Induction of UPR by tombusviruses could facilitate hijacking of pro-viral stress-related chaperones and other proteins to support virus replication. In addition, the UPR-driven enhanced ER membrane expansion, which are subverted by tombusviruses (Fig 1), might favor the co-option of ER resident proteins into VROs. To test these possibilities, we decided to investigate if hijacking of 6 host proteins by TBSV is affected by UPR. The known cellular and pro-tombusviral functions of these proteins are listed in S1 Table.

First, we tested stress-induced cytosolic host factors, including the highly conserved CDC48 AAA ATPase with protein segregase function (also called VCP/p97 in mammals). CDC48 is involved in ER membrane quality control (i.e., ER-associated protein degradation; ERAD), homotypic ER membrane fusion, and autophagy by facilitating the removal and degradation of ubiquitinated ER-membrane proteins [64–66]. CDC48 is a central hub protein that influences the recruitment of several cytosolic proteins to TBSV VROs [67]. Knocking down bZIP28 expression via VIGS resulted in up to ∼40% reduced recruitment of CDC48 in the TBSV VROs (Fig 6A-D). Thus, TBSV seems to exploit UPR to hijack the cytosolic CDC48 into VROs for pro-viral functions.

**Fig 6.**
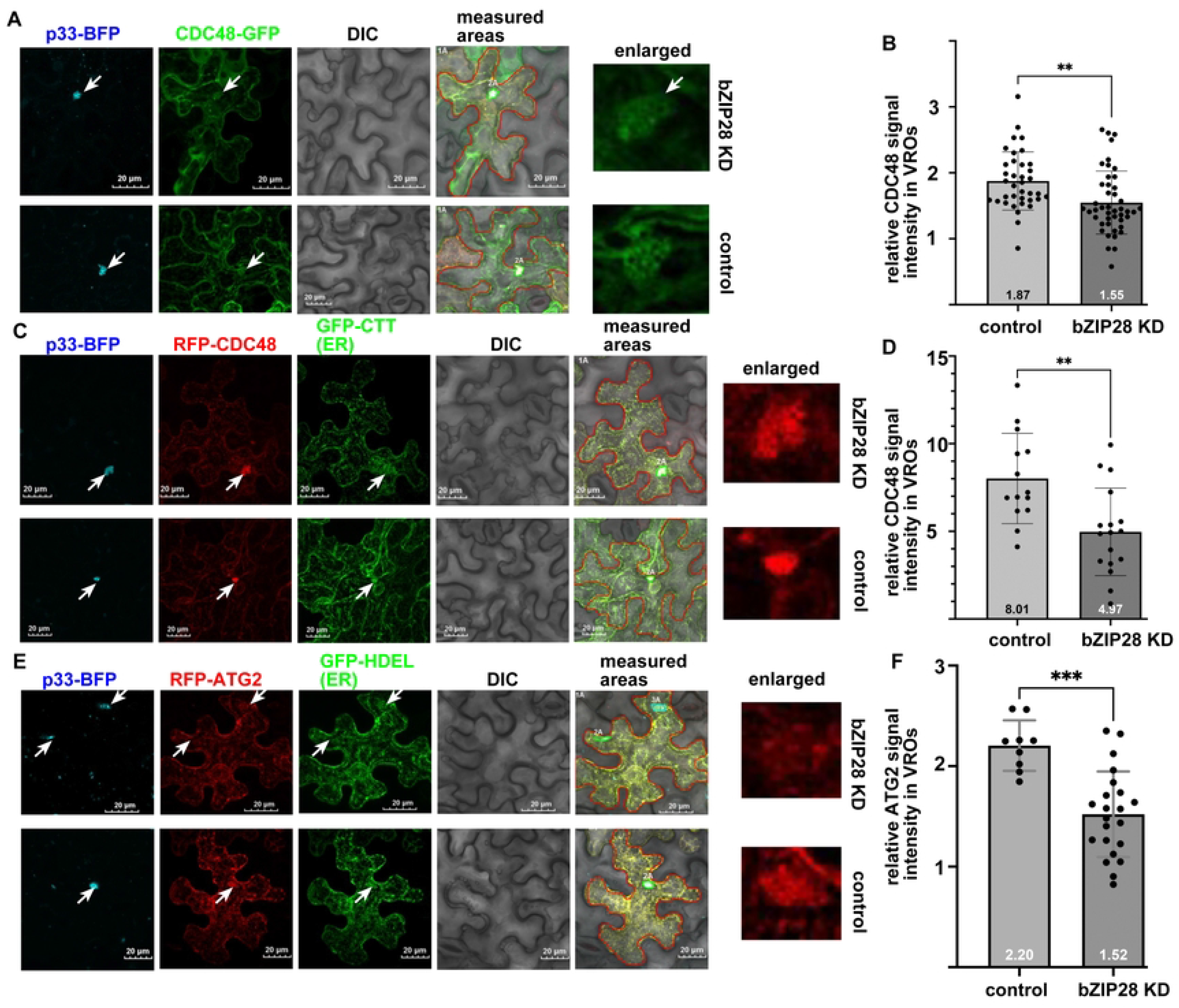
Knockdown of bZIP28 expression inhibits recruitment of cytosolic stress proteins to VROs. (A) Confocal microscopy images (Z-stack) show enrichment of CDC48 in VROs in bZIP28 KD versus control plants. Single VRO (blue) marked by p33-BFP and the enriched CDC48-GFP are marked by arrows. The measured single cell is circled with red line. The CDC48-GFP signal in VRO is also shown in an enlarged image on the right. (B) Graph shows quantification of CDC48-GFP signals in VROs versus in the whole cell (outside of the VRO area). See further details in Fig 1C. (C) Confocal microscopy images (Z-stack) show enrichment of RFP-CDC48 in VROs in bZIP28 KD versus control plants. The ER membrane was marked with GFP-CTT. See further details in panel A. (D) Graph shows the quantification of RFP-CDC48 signals in VROs versus in the cytosol (outside of the VRO) area. See further details in Fig 1C. (E) Confocal microscopy images (Z-stack) show the enrichment of RFP-ATG2 in VROs in bZIP28 KD versus control plants. The ER membrane was marked with GFP-HDEL. See further details in panel A above. (F) Graph shows quantification of RFP-ATG2 signals in VROs versus in the whole cell (outside of the VRO area). See further details in Fig 1C. Each experiment was repeated three times.

Second, we tested another cytosolic host factor, ATG2, which is an essential component of autophagy pathway by delivering phospholipids from the ER for autophagy membrane expansion [68, 69]. TBSV can hijack ATG2 both independently and as part of the autophagy process [70, 71] to facilitate phospholipid enrichment through bulk lipid transport from ER to VROs. bZIP28 knockdown significantly inhibited (by ∼30%) recruitment of ATG2 into VROs (Fig 6E-F). On the contrary, recruitment of the core autophagy protein ATG8f [72] was not significantly affected by inhibition of UPR via VIGS targeting bZIP28, BiP2/4 or bZIP60 (S12A-C Fig). ATG8f is recruited to vir-condensate in VROs to inhibit autophagic flux and protect TBSV from the antiviral autophagic degradation [73, 74]. Thus, TBSV might co-opt ATG8f into VROs independently of UPR pathway. Altogether, these data indicate that TBSV-driven induction of bZIP28 and UPR could facilitate subversion of a select group of stress-induced cytosolic proteins into TBSV VROs for pro-viral functions during replication, whereas other stress-induced cytosolic proteins might be recruited by TBSV via usurping additional pathways.

To test if recruitment of ER-resident host proteins by TBSV is affected by UPR, we transiently expressed GFP-tagged SEC13, which is a coat component of the ER-derived COPII vesicles [75]. SEC13- and RAB1-decorated COPII vesicles are hijacked by TBSV via p33 -RAB1 interaction that provide additional membrane surfaces for VRO biogenesis [67, 76]. Knockdown of bZIP28 expression via VIGS resulted in ∼25% reduced enrichment of SEC13 in TBSV VROs (Fig 7A). We also tested FAD2 fatty acid desaturase, which is involved in ER stress responses in plants [77, 78]. FAD2 interacts with TBSV p33 [79] and FAD2 is recruited into TBSV VROs (S13 Fig). bZIP28 KD resulted in ∼25% reduced enrichment of FAD2 in TBSV VROs (Fig 7C-D). On the contrary, FAD3 phospholipid desaturase [80] is not enriched in TBSV VROs and bZIP28 KD did not affect FAD3 distribution within VROs and ER membranes in cells (S14A-B Fig). We conclude that the recruitment of a select group of ER resident proteins into TBSV VROs is promoted by UPR, further elucidating pro-viral role of UPR in tombusvirus replication. Altogether, regulated induction of UPR pathway by TBSV facilitates hijacking of select group of cytosolic stress factors and ER-resident proteins for pro-viral functions.

**Fig 7.**
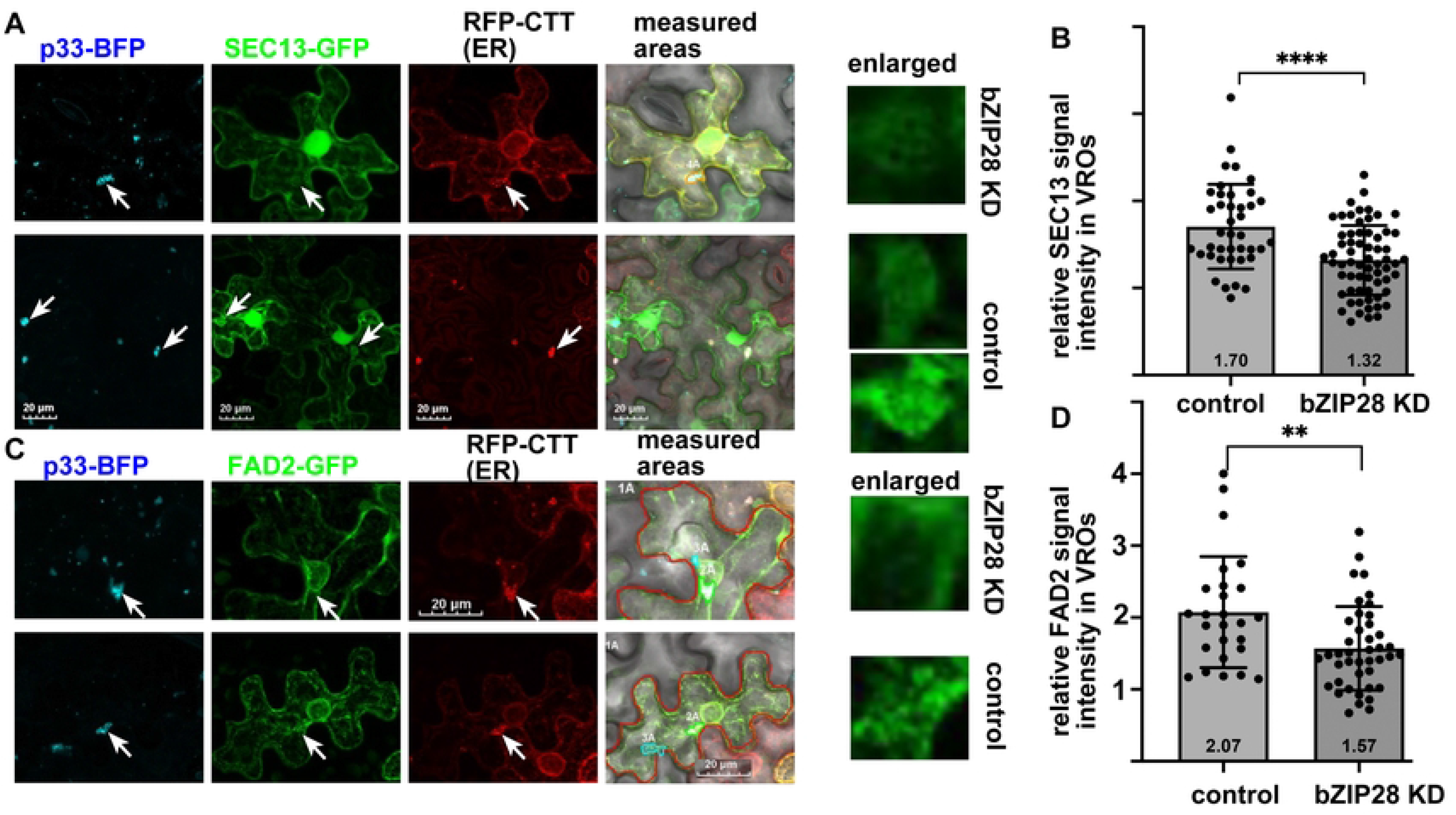
Knockdown of bZIP28 expression inhibits recruitment of ER-resident stress proteins to VROs. (A) Confocal microscopy images (Z-stack) show enrichment of SEC13-GFP in VROs in bZIP28 KD versus control plants. Single VROs (blue) are highlighted by p33-BFP and are marked by arrows. See further details in Fig 6A. (B) Graph shows quantification of SEC13-GFP signals in VROs versus in the whole cell (outside of the VRO area). See further details in Fig 1C. (C) Confocal microscopy images (Z-stack) show enrichment of FAD2-GFP in VROs in bZIP28 KD versus control plants. See further details in Fig 6A. (D) Graph shows quantification of FAD2-GFP signals in VROs versus in the cytosol (outside of the VRO) area. See further details in Fig 1C. Each experiment was repeated three times.

## Discussion

(+)RNA viruses exploit many host resources for their replication, including various subcellular membrane surfaces to build their VROs in a protected microenvironment. The intensive viral protein synthesis, metabolic changes and membrane remodeling by (+)RNA viruses disrupt cellular homeostasis and induce cellular stress that could lead to cell death, which, if happens early, could be detrimental for virus replication. One of the major induced stress responses by a number of (+)RNA viruses is UPR due to exploitation of ER for virus replication. However, some (+)RNA viruses, such as tombusviruses, which usurp peroxisomal or mitochondrial membranes for replication, might be able to escape the antiviral effect of UPR-induced protein degradation (ERAD), autophagy or cell death response. Yet, we find that tombusviruses induce both branches of UPR at a moderate level. UPR induction is likely due to robust enrichment of ER membranes in VROs and the sequestration of the ER-resident BiP via interaction with TBSV p33 replication protein. Induction of UPR is shown by the increased transcription of both (i) bZIP60 (IRE1 effector) and (ii) bZIP28 UPR sensors, (iii) high BiP mRNA and protein levels, and (iv) detection of spliced bZIP60 mRNA during TBSV infection or p33 expression. Interestingly, tombusviruses exploit UPR, because knocking down either bZIP60 or bZIP28 UPR sensors or BiP inhibited virus accumulation. Chemical inhibition of BiP in single plant cells or down-regulation of Kar2p (BiP) in yeast also inhibited TBSV replication. However, high level of Kar2p in yeast or over-expression of BiP4 or expression of the active form-mimicking bZIP28ΔC in *N. benthamiana* inhibited TBSV replication, suggesting that high accumulation level of UPR factors have antiviral effects. High expression of bZIP28ΔC transcription factor inhibited subversion of ER membranes in VROs, further indicating that high level UPR is inhibitory to tombusvirus VRO biogenesis.

Our findings indicate that TBSV could regulate/fine-tune UPR for exploitation without triggering major detrimental antiviral effects. This control of UPR by TBSV might be attained by both direct and indirect mechanisms. Direct UPR control is likely achieved by TBSV via sequestering the activated bZIP28 transcription factor in vir-condensates/VROs, thus preventing robust translocation of bZIP28 into the nucleus. The indirect UPR control could be due to a somewhat limited exploitation/remodeling of ER membrane through building VRCs based on subverted and extensively remodeled peroxisomal membranes by TBSV or mitochondrial outer membranes by CIRV, which circumvent over-exploitation of ER membranes.

How can TBSV benefit from moderate induction of UPR? We observed robust enrichment of ER membranes in VROs that depended on UPR. This suggests that TBSV likely usurps portion of the newly synthesized/expanded ER membranes made as part of the UPR response. UPR induces lipid biosynthesis and alters the ratio of phosphatidylethanolamine (PE) and phosphatidylcholine (PC) [81], which could facilitate biogenesis of VRO membranes. Accordingly, inhibiting either sterol or phospholipid synthesis in the ER greatly inhibited TBSV replication, whereas robust induction of ER membrane expansion due to deletion of the host lipin (i.e., *PAH1* in yeast) promoted the “switching” of TBSV replication to the expanded ER membranes in yeast [82–85]. We also show here that FAD2 phospholipid desaturase enrichment in VROs is affected by UPR. FAD2 has been shown to be part of ER stress responses in plants [77, 78]. Recruitment of FAD2 into VROs suggests that membrane fluidity in VROs could be important for TBSV replication. Indeed, previous lipidomics analysis has shown that unsaturated phospholipids, especially phosphatidylethanolamine (PE), are enriched in TBSV VROs [86]. We propose that induction of UPR facilitates subversion of the expanding ER membranes by TBSV, which then participate in lipid synthesis/modification and vMCS formation between ER and VRO membranes. The subverted ER membranes might also affect vir-condensate formation by providing extended membrane surfaces (see below).

In addition to contributing extended ER membrane surfaces and new lipids for VRO biogenesis, UPR seems to facilitate the p33-driven recruitment of stress-related host factors to VROs. For example, we find that the recruitment of ATG2 autophagy related protein with bulk lipid transfer activity to VROs is affected by UPR. ATG2 bridge-type lipid transfer protein provides phospholipids to greatly expand VRO membranes, likely as a component of vMCS [70, 71]. Another UPR-related host protein is CDC48 (also called VCP/p97) AAA ATPase with unfoldase function, whose recruitment to VROs is dependent on UPR. CDC48 is critical co-opted host factor during TBSV replication by acting as a central hub protein involved in recruitment of VPS34 PI3K kinase, FIS1 mitochondrial fission protein, SEC13 and COPII vesicles and core autophagy proteins into VROs [67]. CDC48 is needed for both assembly and disassembly of the membrane-bound viral replicase-RNA template complex. Additional studies will address if recruitment of CDC48 into VROs by TBSV would affect the ERAD pathway during stress responses. It is likely that induction of UPR helps recruitment of additional stress factors for TBSV replication. For example, previous studies showed that expression of the stress-related cytosolic HSP70s (Ssa1/2p in yeast) is induced to very high levels by tombusviruses [87, 88]. The cytosolic HSP70s are co-opted by TBSV to build VROs and activate the p92 RdRp protein [89–91]. Future studies will establish if recruitment of additional host factors is facilitated by UPR for pro-tombusvirus functions.

We also show that UPR affects recruitment of SEC13 coat protein, part of COPII vesicles, into TBSV VROs. A previous study has shown that TBSV hijacks COPII vesicles through SAR1 GTPase and RAB1 GTPase-dependent mechanism into VROs [76]. This facilitates recruitment of additional host factors and membranes into VROs. Thus, induction of UPR by TBSV affects VRO biogenesis through multiple pathways, highlighting the complex connectivity between UPR and tombusvirus replication.

Interestingly, the recruitment of ATG8f core autophagy protein into VROs was not dependent on UPR. TBSV induces and hijacks selective autophagy to obtain additional phospholipid-rich membranes and to co-opt autophagy-related proteins, such as VPS34 PI3-kinase, for replication that also leads to regulation of the antiviral autophagic flux [73, 74, 92]. Apparently, moderate induction of UPR by TBSV does not trigger the induction of selective autophagy under our experimental conditions. We suggest that selective autophagy might be induced by TBSV independently of UPR. Unlike TBSV, black scorch virus (BBSV) activates UPR, resulting in induction of ER-phagy via Sec62 selective autophagy receptor. This ultimately restricts virus infection [93]. Another example of UPR and autophagy connection is found for potyviruses, whose small replication protein (6K2) induces ER stress, likely through remodeling ER membrane. This in turn leads to upregulation of NBR1 autophagy receptor and ATG8f [94]. The activated selective autophagy facilitates VRCs translocation to tonoplasts (vacuoles), the sites of virus replication.

Based on our data, we propose that the transmembrane TBSV p33 perturbs regions of ER membranes associated with VROs and p33 binds to BiP chaperone, which leads to induction of both UPR branches (Fig 8A-B; #3). As part of UPR pathway, the newly generated ER membranes and selected stress-induced proteins, such as CDC48 unfoldase, FAD2 lipid desaturase and ATG2 bulk lipid transport protein and COPII vesicles, are hijacked by TBSV for VRO biogenesis (Fig 8B, #4-5). Hijacking CDC48 by TBSV might also inhibit the ERAD pathway (Fig 8B, #6-7). In parallel, p33 binds to and captures the activated cytosolic bZIP28 transcription activator into vir-condensates to regulate/fine-tune UPR response (Fig 8B, #10). The moderate induction/fine-tuning of UPR may restrict the full activation of autophagy and cell death pathways (Fig 8B, #9). Because TBSV exploits the peroxisome membranes and CIRV usurps the mitochondrial outer membranes to form VROs, tombusviruses could limit ER stress and avoid the early induction of PCD by UPR, thus prolonging viral replication cycle in infected cells. Unlike tombusviruses, animal and plant (+)RNA viruses replicating in ER membranes induce dramatic ER remodeling that leads to elevated UPR. These viruses may need strong suppression of possible UPR-induced ER-phagy and/or early apoptosis to prolong virus-supportive ER microenvironment [27, 28, 95].

**Fig 8.**
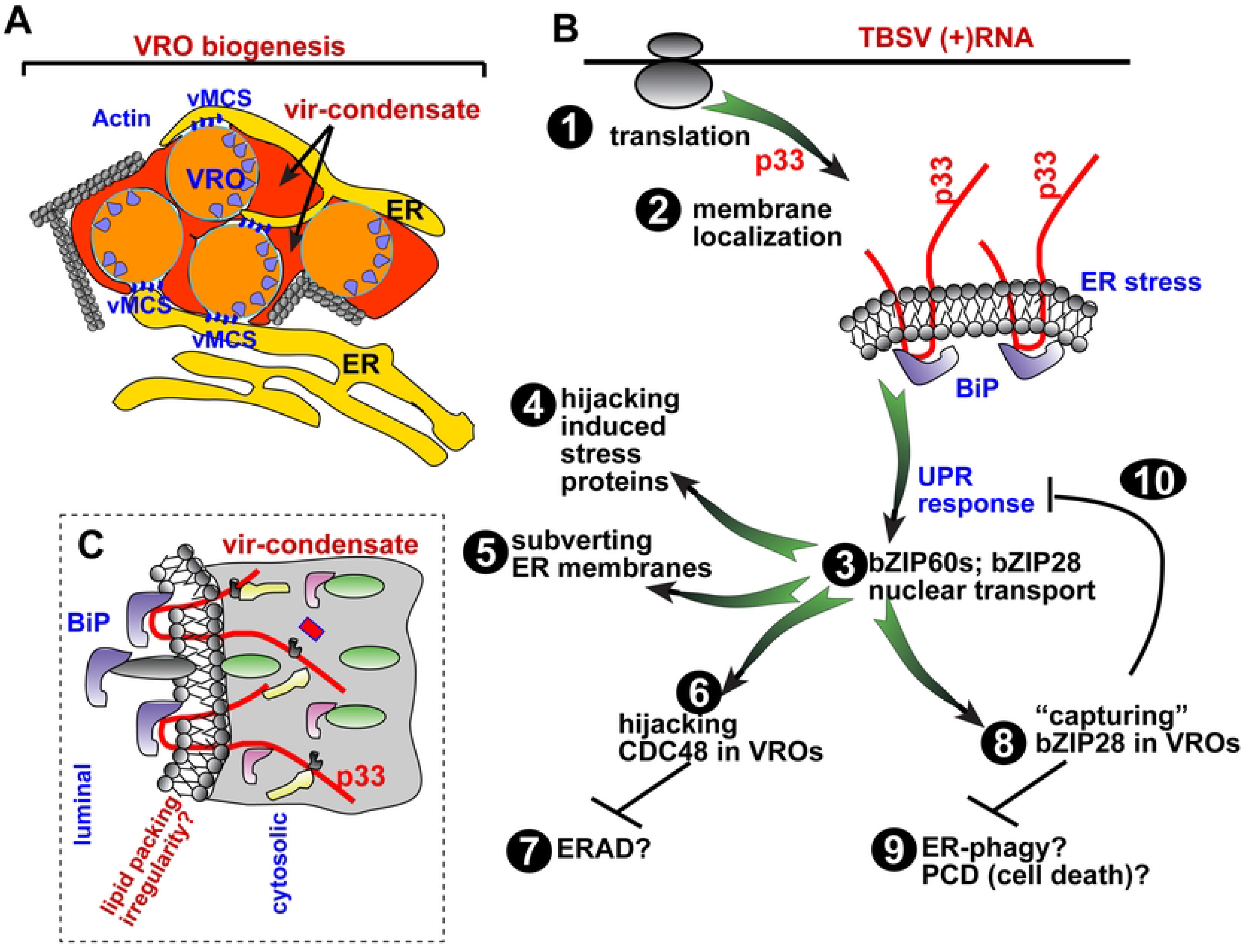
A model illustrating the role of UPR in biogenesis of TBSV-induced VROs. (A) A scheme of TBSV VRO consisting of clustered co-opted peroxisomes, which form vMCS with hijacked ER membranes. The vir-condensate fills the space between the co-opted membranes and actin filaments. (B) A model on regulation and exploitation of UPR by TBSV. After TBSV genomic RNA translation, p33 replication protein is inserted into peroxisomal and ER membranes (step #2), inducing ER stress due to binding to BiP ER luminal chaperone. The activated IRE1/bZIP60 and bZIP28 pathways (step #3) lead to induction of stress-related proteins, such as ATG2, FAD2 and CDC48, which are hijacked into VROs (step #4), whereas UPR-driven ER membrane expansion is subverted to support vMCS/lipid transport and VRO membrane biogenesis (step #5). Hijacking the UPR-induced CDC48 AAA ATPase in VROs (step #6) might block degradation of the ER-membrane-bound p33 by the ERAD pathway (step #7). The UPR response is regulated/fine-tuned (step #10) by capturing/sequestering the activated bZIP28 transcription factor in vir-condensates (step #8), thus, blocking its nuclear translocation (step #10) and possibly inhibiting ER-phagy and preventing cell death induction by prolonged UPR (step #9). (C) The proposed role of vir-condensate and the ER-localized p33 transmembrane protein in induction of lipid packing irregularities in subverted ER membrane patches, which might lead to sequestration of BiP to these membrane areas and induction of UPR.

We also propose that the TBSV p33 with two transmembrane domains could decorate a patch of co-opted ER membrane surface, including vMCS, although VRCs are formed in subverted peroxisomal membranes during natural infections [13, 14]. ER-localized p33 in collaboration with the proximal cytosolic vir-condensate, which contains high density of co-opted client host proteins associated with VRO membranes might induce deformation of the subverted ER membrane patch, thus causing lipid packing irregularity and lipid demixing in one or both leaflets of the ER membrane (Fig 8C). This ER membrane remodeling in combination with p33 binding to BiP is proposed to sequester BiP to the deformed ER luminal membrane surface. Accordingly, p33 mutants, which induce more dynamic, less dense vir-condensates [19] showed greatly reduced BiP recruitment and ER enrichment in VROs and limited accumulation of active bZIP60s mRNAs when compared to wt p33. Altogether, we propose that dense vir-condensate on the cytosolic side and the recruited BiP molecules on the luminal side of the remodeled ER membrane in collaboration with ER-localized p33 leads to induction of UPR to support viral replication (Fig 8C). Reshaping of ER membranes via biomolecular condensates have been shown for ATG18 autophagy protein through wetting interaction [96] and cytosolic SCOTIN condensates, which interacts with ER and induce UPR [97].

Overall, tombusviruses induce UPR to provide several stress-related host factors for VRO biogenesis and sophistically exploit the ER network for virus replication.

## Materials and methods

### Plant materials, yeast strains, and plasmids

Wild-type *N. benthamiana* plants were grown in a greenhouse for four weeks and used in the experiments described in this study. The *Saccharomyces cerevisiae* strain BY4741 (Open Biosystems) was stored at −80 °C. To generate Gal1::KAR2 mutant strain, G418 resistance gene KanMX4 was PCR-amplified using pYM-N22 as template and primers #8354 and #8355. Then, the PCR product was transformed into BY4741 as described [98]. Plasmids and primers used in this study are listed in S2–S4 Tables.

### Analysis of virus replication in yeast

To examine the role of yeast *KAR2* in TBSV replication, we used both wild-type BY4741 and Gal1::KAR2 strains in this study. In the Gal1::KAR2 strain, Kar2p expression is driven by the *GAL1* promoter upon galactose supplementation. Yeast strains were co-transformed with the following plasmids: LpGAD-Cup-His-p92, UpCM189-Tet-DI72, and HpGBK-Cup-Flag-p33, the transformed yeasts were grown on SC-ULH^−^ medium (lacking uracil, leucine, and histidine) and supplemented with 2% galactose, at 30℃. The colonies were streaked on (SC-ULH^−^) medium plates with 2% glucose to repress endogenous Kar2p expression for 27 hours. Each colony was then transferred and divided into four aliquots containing (SC-ULH^−^) medium supplemented with 2% galactose to allow varying levels of endogenous Kar2 expression for 0 h, 2 h, 4 h, or 6 h (in the presence of 50 μM CuSO₄ to launch TBSV replication). To maintain a uniform 24-hour total TBSV replication period, yeast cultures induced with galactose were transferred to SC-ULH^−^ medium supplemented with 2% glucose and 50 μM CuSO₄ for the remainder of the 24-hour incubation. Yeast cultures were then harvested for RNA and protein extraction using methods previously described [99].

### Protoplasts preparation, infectious viral RNA transfection, and HA15 chemical treatment

Protoplasts were isolated from *N. benthamiana* leaves by treatment with cellulase and macerase pectinase (Calbiochem) for 3 h. Following digestion, protoplasts were filtered and washed to remove residual enzymes, as previously described [100]. Protoplasts density was determined using a hemocytometer. Subsequently, aliquots of 2×10^4^ protoplasts were prepared per assay. For transfection, an aliquot of 3 μg of total RNA, extracted from tombusvirus-infected leaves, was added to each protoplasts preparation for 10 min. The transfection buffer was then replaced with incubation medium, and the protoplasts were maintained for 24 h to allow for viral replication prior to total RNA or protein harvesting.

HA15 (Cat. No: HY-100437, MCE, US) treatment was performed in *N. benthamiana* protoplasts prepared as described above. After transfection with infectious viral RNA, protoplasts were washed and replaced with incubation medium containing either DMSO or 2 μM HA15 and maintained for 24 h for viral replication, followed by protein and RNA analysis.

### Confocal microscopy-based quantification of ER enrichment within VROs

To quantify the relative accumulation of ER within VROs in comparison with the remaining portion of the cell, *Agrobacterium* strains harboring plasmids pGD-p33-BFP (VRO marker), pGD-RFP-CTT (ER marker), and pGD-2xGFP-NLS (nuclear marker) were mixed and co-infiltrated into *N. benthamiana leaves*. At 2 to 2.5 days post-inoculation (dpi), leaf samples were collected and imaged via confocal microscopy. Z-stacks were acquired for individual cells and compressed into maximum intensity projections for quantitative analysis. Regions of interest (ROIs) were outlined to define the VRO area (area B) and the remaining part of the cell excluding the VRO (area A). The average signal intensity of the ER marker was measured for each ROI, and VRO induced ER accumulation was expressed as the intensity ratio of area B to area A (Ratio = average signal intensity of B/A). Note that we preferentially selected those fluorescent cells for quantitative analysis, which were surrounded by nonfluorescent cells to ensure accurate signal quantification. For each treatment, 4 to 6 leaves were selected. Approximately 8 cells per leaf were randomly chosen for Z-stack imaging, and all experiments were repeated independently at least three times.

To investigate whether BiP and NbbZIP28 and NbbZIP60 transcription factors regulate recruitment of induced stress factors to VROs, confocal microscopy analysis was performed using *N. benthamiana* plants in which BiP2/4, bZIP28, or bZIP60 were individually knocked down via VIGS. Twelve days post-VIGS, leaves were co-infiltrated with *Agrobacterium* strains harboring pGD-AtSEC13-GFP, pGD-AtFAD2-GFP, pGD-RFP-AtATG2, pGD-eGFP-AtFAD3, pGD-ATG8f-GFP, pGD-NbCDC48-RFP, pGD-NbCDC48-GFP, pGD-p33-BFP (VRO marker), pGD-RFP-CTT (ER marker), or pGD-2xGFP-NLS (nuclear marker). Samples were collected and imaged by confocal microscopy. Z-stack image acquisition and signal intensity ratio analysis (ratio = average signal intensity of B/A) was determined as described above for the ER enrichment assay. Additional methods are presented in S1 text.

## Supporting information

### S1 Text. Supplementary Materials and Methods

**S1 Fig. Enrichment of ER membranes within TBSV VROs in *N. benthamiana* leaves.** (A) Confocal laser scanning microscopy images showing the co-localization of TBSV p33-BFP (blue) and the RFP-CTT ER membrane marker (red) in VROs in *N. benthamiana* leaf epidermal cells. Note the intense accumulation of the RFP-CTT signal in p33-formed large punctate VRO structures (indicated by white arrows) relative to the surrounding cytoplasm. The reduced RFP-CTT accumulation in the cortical ER network at perinuclear area is marked with yellow arrows. (B) Subcellular distribution of the RFP-CTT ER membrane marker in the absence of TBSV p33. RFP-CTT predominantly localizes to the perinuclear region (yellow arrows) and forms a typical reticular network throughout the cytosol. Scale bars represent 20 *μ*m. Each experiment was repeated more than three times.

**S2 Fig. Increased accumulation of unspliced bZIP60 mRNA transcription during CIRV infection in *N. benthamiana*.** Real-time RT-qPCR analysis shows the relative mRNA expression level of unspliced bZIP60 (bZIP60u) mRNA in mock-inoculated (M) and CIRV-infected *N. benthamiana* leaves at 24, 50, and 60 h post-inoculation (hpi). Note the significant increase of bZIP60u mRNA levels during later stages of CIRV infection (50 and 60 hpi) compared to control plants. Expression levels were normalized to tubulin mRNA as an internal reference. Error bars represent ±“SD”. Statistical significance was determined by Student’s *t*-test (\*\**p*<0.01, *** *p*<0.001, ns = not significant). Each experiment was repeated more than three times.

**S3 Fig. Expression of host UPR-related genes during TBSV replication in *N. benthamiana*.** (A) Schematic representation of the transient expression of TBSV replication proteins (p33 and p92^pol^) and the viral replicon RNA (repRNA) under the control of the cauliflower mosaic virus (CaMV) 35S promoter after agroinfiltration into *N. benthamiana* leaves. (B) RT-qPCR analysis of mRNA expression levels for host UPR genes (BiP, bZIP28, unspliced bZIP60u, and spliced bZIP60s) in *N. benthamiana* leaves at 12, 24, and 48 h post-agroinfiltration. Treatments include empty vector (EV), co-expression of replication proteins (p33 + p92^pol^), and viral replication (p33 + p92^pol^ + repRNA). Note the early induction of BiP, bZIP28, and bZIP60u at 24 hpi in the presence of p33 + p92^pol^, and the strong activation of bZIP60u and bZIP60s at 48 hpi during active viral replication (p33 + p92^pol^ + repRNA). Expression levels were normalized to tubulin mRNA as an internal control. See details in Fig 2. Each experiment was repeated three times.

**S4 Fig. Overexpression of Kar2p inhibits TBSV repRNA accumulation in yeast.** Top panel: Western blot shows the accumulation of Kar2p in *GAL1::KAR2* yeast (left panel) and control wild-type BY4741 yeast (right panel) harboring TBSV replication plasmids. Yeasts were streaked on glucose plates for 18, 24, 27, or 29 h, followed by culturing in galactose-containing media for 12, 6, 3, or 1 h, respectively, to regulate Kar2p expression. Subsequently, yeasts were transferred to glucose-containing media (GLU) for 24 h to shut off *GAL1*-driven Kar2p expression and, in parallel, induce virus replication. Accumulation of Kar2p and TBSV replication protein p33 was detected by western blotting using anti-Kar2p and anti-Flag antibodies, respectively. Coomassie blue staining of total protein serves as a loading control. Bottom panels: TBSV repRNA accumulation was measured by northern blot analysis. Relative repRNA levels (%) were normalized to ribosomal RNA (rRNA). Note that both prolonged overexpression of Kar2p (short glucose shutoff / long galactose induction) and depletion of Kar2p (long glucose shutoff / short galactose induction) result in decreased repRNA accumulation relative to optimal Kar2p levels, demonstrating that an optimal range of Kar2p is required for efficient TBSV replication.

**S5 Fig. Chemical inhibition of BiP by HA15 suppresses CIRV replication in protoplasts.** (A) Northern blot analysis shows the effect of the specific BiP inhibitor HA15 on CIRV genomic RNA (gRNA) and subgenomic RNAs (sgRNA1 and sgRNA2) accumulation in *N. benthamiana* protoplasts. Protoplasts were treated with DMSO (control, lanes 1–4) or 2 *μ*M HA15 (lanes 5–8) after transfection with infectious viral RNA. Relative gRNA levels (%) was normalized to ribosomal RNA (rRNA). (B) Light microscopy images show intact morphology and viability of *N. benthamiana* protoplasts treated with DMSO or 2 *μ*M HA15 for 24 hours, confirming that the inhibitory effect on viral replication is not due to phytotoxicity. (C) Real-time RT-qPCR analysis of BiP2/4 mRNA expression levels in mock-inoculated and TBSV-infected *N. benthamiana* protoplasts treated with 2 *μ*M HA15. Expression levels were normalized to tubulin as an internal reference. See details in Fig 3B. This experiment was repeated three times.

S6 Fig. Knockdown of UPR-related ER chaperone BiP2/4 and transcription factors bZIP60 and bZIP28 inhibits tombusvirus replication in *N. benthamiana*. (A) VIGS-based knockdown of BiP2/4 expression decreases CIRV genomic RNA accumulation in *N. benthamiana*. Top panel: Northern blot analysis shows CIRV RNA accumulation in BiP2/4-silenced (BiP2/4 KD, lanes 5– 8) and control (lanes 1–4) plants. The percentage of gRNA accumulation is quantified relative to the control (set as 100%) (± SD). Ethidium bromide-stained rRNA is shown as a loading control. Middle and bottom panels: Semi-quantitative RT-PCR validation shows the reduction of BiP mRNA levels in BiP2/4 KD plants, with Tubulin mRNA serving as an internal control. Phenotypic images at the bottom displays the growth and symptom development of control and BiP2/4 KD plants. (B) Knockdown of BiP2/4 inhibits Cucumber necrosis virus (CNV) replication in *N. benthamiana*. Northern blot analysis was performed to detect CNV gRNA and sgRNAs in control (lanes 1–4) and BiP2/4 KD plants (lanes 5–8). See further details in panel A. (C) VIGS-based knockdown of bZIP60 reduces CNV replication in *N. benthamiana*. Northern blot shows CNV RNA accumulation in control vs. *bZIP60* KD plants. See further details in panel A. (D) VIGS-based knockdown of bZIP28 expression suppresses CNV replication in *N. benthamiana*. Northern blot shows CNV RNA levels in control and bZIP28 KD plants. (E) VIGS-based dual knockdown of bZIP28 and bZIP60 inhibits TBSV replication in *N. benthamiana*. Northern blot shows TBSV RNA levels in control and bZIP28/bZIP60 double-knockdown plants. Bottom panels: RT-PCR showing the reduced expression levels of both bZIP60 and bZIP28 mRNAs in double-knockdown plants. Tubulin mRNA was analyzed as an internal control. See further details in panel A. Each experiment was repeated more than three times.

**S7 Fig. Recruitment of BiP4 by CIRV p36 replication protein in VROs in plant cells.** Confocal laser scanning microscopy images show the subcellular localization and redistribution of cellular organelle markers in *N. benthamiana* epidermal cells. Top and middle panels: Co-expression of CIRV p36-BFP with the ER lumen marker BiP4*-RFP (BiP4-RFP-HDEL) and the mitochondrial marker TIM21-GFP during CIRV infection. Expression of p36-BFP induces BiP4 accumulation in VROs decorated with mitochondrial marker (TIM21-GFP). Bottom panel: Confocal images show the localization of mitochondrial marker (COX IV-BFP), BiP4*-RFP, and ER marker (eGFP-HDEL) in the absence of viral replication proteins. Note that BiP4 is present in the reticular ER network. Scale bars represent 5 µm or 2 µm as indicated in panels. These experiments were repeated three times.

**S8. Factors affecting BiP accumulation and ER membrane enrichment in VROs.** (A) Schematic representation of p33 deletion mutants within the loop region located between the two transmembrane segments of p33. The various domains and functions within the cytosolic exposed N- and C-terminal domains in p33 are also shown. (B) Top panel: Western blot analysis of co-purified Kar2p with TBSV Flag-p33 or its shown deletion mutants from solubilized yeast membrane fraction. We used anti-Kar2p antibody and anti-Flag antibody as shown. Bottom panels: Western blot of Kar2p and Flag-p33 or mutants in the total yeast extracts. See further details in Fig 4F. (C) Schematic representation of the p33 C-terminally truncated mutants carrying either the short IDR1 (p33-sIDR1) or the full IDR1 sequences (p33-IDR1). Note that these p33 mutants induce the formation of dynamic liquid-like vir-condensate associated with VROs. This is in contrast with the gel-like vir-condensate formed by wt p33-BFP [19]. (D) Control confocal microscopy images show the co-localization of BiP4*-RFP and wt p33-BFP within the VROs (white arrows). (E) Confocal microscopy images show the co-localization of BiP4*-RFP with p33-sIDR1-BFP (See panel C). Note the altered BiP4*-RFP localization pattern that unravel BiP4*-RFP is mostly present in the periphery of VROs induced by p33-sIDR1-BFP. (F) Real-time RT-qPCR analysis shows the relative mRNA expression level of spliced bZIP60 (bZIP60s) mRNA in *N. benthamiana* leaves expressing p33-BFP or p33-sIDR1-BFP 2.5 d after agroinfiltration. See further details in S2 Fig. Each experiment was repeated. (G) Schematic representation of the “killswitch approach” to harden/solidify the vir-condensate associated with TBSV VROs. The Killswitch peptide-fused ALFA nanobody specifically recognizes the ALFA-tagged p33 of TBSV. The Killswitch peptide promotes specific and stable self-interactions that affect protein mobility and change condensates structures via enhanced protein interactions [63]. (H) Confocal images show that the expression of nbALFA-Killswitch induces large aggregates/inclusions (pointed at by yellow arrows) within VROs (white arrows) formed by ALFA-tagged p33 in *N. benthamiana* cells. These VROs still contain the co-localized BiP4*-RFP. (I) Control confocal images show co-localization of BiP4*-RFP and p33-ALFA within VROs (white arrows) in *N. benthamiana* cells. Each experiment was repeated.

**S9 Fig. Accumulation of UPR stress sensors IRE1 and bZIP28 within TBSV VROs.** (A) Confocal images show co-localization of IRE1a-RFP or IRE1b-RFP with p33-BFP and ER membrane marker (eGFP-CTT). In p33-expressing cells, IRE1a-RFP and IRE1b-RFP are recruited into large p33-containing VROs (indicated by white arrows). In control cells expressing peroxisomal marker BFP-SKL, IRE1a-RFP and IRE1b-RFP display typical ER localization patterns (yellow arrows show perinuclear ER rings). (B) Recruitment and nuclear translocation of NbbZIP28a. Top: Confocal analysis demonstrates the recruitment of full-length RFP-bZIP28a to TBSV p33-BFP induced VROs that are enriched with ER membranes (see GFP-CTT marker). Center: Whereas the whole cell imaging shows both VRO targeting (white arrows) and nuclear translocation (yellow arrows) of RFP-NbbZIP28a in p33-expressing cells. In control cells expressing peroxisomal marker BFP-SKL, RFP-NbbZIP28a displays both nuclear (yellow arrow) localization and distribution in ER network. Bottom: Confocal analysis demonstrates colocalization of RFP-NbbZIP28b with p33-BFP decorated VROs in cells. Images on the right: Treatment with Tunicamycin (positive control) induces full nuclear localization of RFP-NbbZIP28a. The nucleus is marked with 2xGFP-NLS. These experiments were repeated three times.

**S10 Fig. Characterization of the cellular distribution of the activated bZIP28ΔC UPR transcription factor in the presence of viral replication proteins.** (A) Confocal laser scanning microscopy images show the co-localization of CIRV p36-BFP and the active form-mimicking RFP-bZIP28ΔC in VROs versus the nucleus marked by 2xGFP-NLS in *N. benthamiana* epidermal cells. White arrows point to VROs formed by p36-BFP, whereas the nucleus is indicated by yellow arrows. (B) BiFC assay demonstrates *in vivo* interaction between p36-cYFP and nYFP-bZIP28ΔC in VROs marked with the mitochondrial marker (COX IV-BFP). ER was visualized with RFP-CTT. The bottom panel shows the negative control using GST-cYFP. (C) Mobility of bZIP28ΔC within CIRV VROs is determined by FRAP analysis. Confocal images of VROs expressing RFP-bZIP28ΔC or CIRV p36-BFP before photobleaching, immediately after bleaching (0 s), and during recovery (120 s). Photobleached regions of interest (ROIs) are circled in green. Scale bars represent 5 µm. (D) Quantification of fluorescence recovery for RFP-bZIP28ΔC and p36-BFP over a 120 s period. Error bars represent ± SD (*n* = 12). (E) Confocal laser scanning microscopy images show the co-localization of TBSV p33-sIDR1-BFP and the active form-mimicking RFP-bZIP28ΔC in VRO in *N. benthamiana* epidermal cell. (F) Dynamic mobility of bZIP28ΔC within VRO-like structure induced by TBSV p33-sIDR1-BFP expression is determined by FRAP analysis. Confocal images of VROs (circled by red lines) before photobleaching, immediately after bleaching (0 s), and during recovery (60 s). Photobleached regions of interest (ROIs) are circled in green. Scale bars represent 5 µm. (G) Quantification of fluorescence recovery for RFP-bZIP28ΔC and p33-sIDR1-BFP over a 60 s period. Error bars represent ± SD (*n* = 12). Experiments were repeated three times.

**S11 Fig. Transient expression of active-form-mimicking bZIP28ΔC protein inhibits the enrichment of ER membranes in p33-induced VROs and TBSV replication.** (A) Top panel: Confocal microscopy images (Z-stack) show co-localization of TBSV p33-BFP and RFP-CTT ER membrane marker in VROs in *N. benthamiana* leaves transiently expressing bZIP28ΔC. The VROs are marked by white arrows, whereas the nucleus (marked with 2xGFP-NLS) is pointed at by yellow arrows. Bottom panel: Control experiment in *N. benthamiana* leaves agroinfiltrated with empty vector. (B) Graph shows the quantification of RFP-CTT (ER) signals in VROs versus in the whole cell (outside of the VRO area). (C) Over-expression of Flag-tagged bZIP28ΔC inhibits TBSV replication in *N. benthamiana*. Northern blot analysis was performed to detect TBSV gRNA and sgRNAs in control (lanes 1–4) and Flag-bZIP28ΔC leaves (lanes 5–8). Western blot was done using anti-Flag antibody. (D) Over-expression of BiP4*-RFP inhibits TBSV replication in *N. benthamiana*. Northern blot analysis was performed to detect TBSV gRNA and sgRNAs in control (lanes 1–4) and BiP4*-RFP leaves (lanes 5–8). Western blot was done using anti-BiP antibody. Experiments were repeated three times.

**S12 Fig. Knockdown of UPR components does not affect the recruitment of ATG8f autophagy protein to VROs.** (A) Confocal microscopy images show the accumulation of GFP-ATG8f in TBSV VROs (marked with white arrow) in bZIP28 KD and control *N. benthamiana* cells. RFP-CTT was used as an ER marker. Scale bars represent 20 µm. (B) Quantitative analysis of relative GFP-ATG8f enrichment in VROs in control versus bZIP28 KD leaves. Each dot represents data from an individual VRO. (C) Quantitative measurement of relative GFP-ATG8f fluorescence intensity in VROs in control, BiP KD, and bZIP60 KD plants. Error bars represent ± SD (*n* ≥ 20). *ns*, non-significant (*P* > 0.05, Student’s *t*-test). Each experiment was repeated three times.

**S13 Fig. Recruitment of *Arabidopsis* fatty acid desaturase AtFAD2 into TBSV VROs in plant cells.** (A) Left panel: Confocal laser scanning microscopy images show the recruitment of C-terminally tagged AtFAD2 protein to TBSV VROs in a single *N. benthamiana* epidermal cell. Right panel: Magnified image of a single p33-BFP decorated VRO with enriched AtFAD2-RFP. Bottom panel: Distribution of AtFAD2-RFP displays the reticular ER network and perinuclear ER rings (indicated by yellow arrows). (B-C) Confocal laser scanning microscopy shows the recruitment of N-or C-terminally eGFP-tagged AtFAD2 protein to p33-BFP-decorated VROs. See details in panel A above. Each experiment was repeated three independent times with similar results.

**S14 Fig. Knockdown of bZIP28 does not affect the recruitment of fatty acid desaturase FAD3 to VROs.** (A) Confocal images show the localization of GFP-FAD3, ER marker (RFP-CTT), and TBSV p33-BFP in bZIP28 KD versus control *N. benthamiana* plants. White arrows point to VROs enriched with the ER network. Differential interference contrast (DIC) overlays display cell boundaries (far-right panels). Scale bars represent 20 µm. (B) Quantitative measurement of relative GFP-FAD3 fluorescence intensity in VROs in control and bZIP28 KD leaves. Individual dots represent measurements from single VROs. Statistical analysis shows no significant difference (*ns*, *P* > 0.05, two-tailed Student’s *t*-test). Error bars represent ± SD. Experiments were repeated three independent times.

S1 Table. Stress-induced host factors tested in this study. (DOCX)

S2 Table. Primers used in this study. (DOCX)

S3 Table. Plasmids constructed in this study. (DOCX)

S4 Table. Other plasmids used in this study. (DOCX)

## Acknowledgements

The authors thank Dr. Judit Pogany for critical reading of the manuscript. The authors thank Dr. Zhike Feng for his early work on the role of BiP in TBSV replication in the Nagy lab.

## Author contributions

**Conceptualization:** Yuyan Liu and Peter D. Nagy.

**Data curation:** Yuyan Liu.

**Formal analysis:** Yuyan Liu, Wenwu Lin and Peter D. Nagy.

**Funding acquisition:** Peter D. Nagy.

**Investigation:** Yuyan Liu and Wenwu Lin.

**Methodology:** Yuyan Liu and Wenwu Lin.

**Project administration:** Peter D. Nagy.

**Supervision:** Peter D. Nagy.

**Visualization:** Yuyan Liu, Wenwu Lin and Peter D. Nagy.

**Writing -original draft:** Yuyan Liu, Wenwu Lin and Peter D. Nagy.

**Writing – review & editing:** Peter D. Nagy.

